# Insulin is predominantly anti-catabolic, not anabolic, for circulating nutrient stores

**DOI:** 10.64898/2026.12.07.772023

**Authors:** Will Doxsey, Bo Yuan, Özlem Tok, Yanshan Liang, Yann Cormerais, Brendan D. Manning, Sheng Tony Hui

## Abstract

Insulin is classically defined as an anabolic hormone, promoting storage of circulating nutrients. Although mechanistic links from insulin to biosynthetic pathways controlling nutrient storage are well established, the magnitude by which insulin impacts functional outputs of these pathways remains unclear. Here, using *in vivo* fluxomic analysis, we systematically quantified the effects of insulin on storage and oxidation fluxes of all major classes of circulating energy nutrients. These quantitative flux results support a new paradigm of insulin action. Under physiological feeding or hyper-insulinemic euglycemic clamp, total tissue glucose uptake increased without elevating the proportion of glucose diverted to storage, challenging the anabolic role of insulin. Equally striking, insulin failed to increase the storage of circulating fatty acids or amino acids. Storage of fatty acids was not elevated under clamp conditions when fatty acid levels were restored by intralipid infusion. Storage of amino acids was not increased under physiological feeding or clamp conditions. In contrast, insulin robustly repressed the degradation of nutrients stores. Thus, contrary to current view, insulin drives nutrient accumulation by preventing storage depletion, rather than directly stimulating storage. These findings redefine the physiological actions of insulin and highlight potential decoupling between mechanistic links and functional phenotypes, both of which are necessary for understanding biological systems.

---

Insulin is a central hormone for maintaining systemic metabolic homeostasis. Most prominently, insulin is known as an anabolic hormone that promotes the storage of circulating nutrients^1^. This view is supported by extensive studies identifying mechanistic links between insulin signaling and biosynthetic pathways of various nutrient stores. For example, insulin regulates the key enzyme for glucose storage, glycogen synthase (GS)^2,3^, through its repressor GSK-3^4^ and indirectly through allosteric activation^5,6^. Insulin is also known to exert anabolic effects on amino acid storage into protein through activation of mTORC1, mediated by 4E-BP1/eIF4E^7,8^ and S6K1^8,9^ to increase protein synthesis^10,11^. In addition, insulin promotes the storage of free fatty acids (FFAs) as triglycerides (TGs) through its regulation of SREBP^12,13^. While these mechanistic links support an anabolic role of insulin, to what extent the links manifest as anabolic actions under *in vivo* physiological settings requires functional studies.

Current evidence from functional studies does not unambiguously support an anabolic action by insulin to store circulating nutrients. This is most evident in the case of circulating FFAs, where studies showed suppressed rather than elevated FFA storage under euglycemic hyper-insulinemia experimental conditions (glucose clamp)^14-16^. While this suppression could be due to decreases in FFA levels as a result of insulin dampening systemic lipolysis, a more recent study controlling for circulating FFA levels reported no change in FFA storage^17^. Thus, despite the often-cited anabolic role of insulin on FFA storage^1^, it is not supported by existing functional studies.

In the case of amino acids, studies have shown contradictory results but those supporting the lack of Insulin’s anabolic action on protein synthesis clearly outnumber those claiming otherwise^18-24^. Initial reports showed that insulin reduced proteolysis and did not increase storage of amino acids under glucose clamp, with the caveat that amino acid levels decreased under clamp^19,25-28^. Subsequent papers maintaining amino acid levels under glucose clamp showed that amino acid concentration was the sole factor in storage of amino acids regardless of insulin action^20,26,29,30^, meaning insulin was dispensable for protein synthesis. Later multiple studies used a perfused limb model to isolate insulin action without perturbing systemic nutrient levels. Although these studies used the same technique, they reached contradictory conclusions on insulin’s control of protein synthesis^21,31-39^. The inconsistent results could be due to uncontrolled variables such as blood flow in the perfused limb model^23,40^, suggesting that this system does not give reliable results. More recently, with modern flux techniques a study showed that post prandial protein synthesis is not elevated^41^. Thus, existing literature does not establish insulin’s functional role on amino acid storage and protein synthesis, in opposition to what has been shown mechanistically.

Regarding glucose, there appears to be strong literature support for insulin’s anabolic action on its storage. However, there are potential logical pitfalls and experimental caveats in said literature. First, the most well-known action of insulin is elevating glucose clearance from circulation^42-45^. This may appear to support insulin increasing glucose’s storage into tissues, but as the glucose that enters tissues can either be oxidized or stored, glucose uptake alone cannot be taken as anabolic action. In fact, postprandial increases in insulin are accompanied by both increased glycogen synthesis and a shift toward glucose oxidation. The latter is evident in the common observation of increased respiratory exchange ratio (RER) upon feeding^46^. Thus, potent insulin action on glucose clearance does not necessarily mean an anabolic action. Second, a series of recent studies directly challenged the functional importance of insulin’s signaling link to glycogen synthesis via glycogen synthase kinase (GSK)^3,5,6,47^. In these studies, genetic ablation of phosphorylation sites on GSK had little to no effect on glycogen synthesis flux or glycogen content in the muscle or liver. This is shocking as this phosphorylation site was one of the first discovered mechanistic links from insulin to glycogen synthesis and it went unchallenged for over half a century. Third, there are important caveats in the studies that specifically examined glucose storage flux in relation to insulin levels and concluded that insulin promotes the storage of glucose^14,48-51^. One technical caveat is that these studies used RER to estimate glucose oxidation and storage flux instead of directly tracing nutrient oxidation and storage using isotopes, meaning that they measure total CO_2_ production and make assumptions as to where these carbons were derived from. More importantly, a conceptual caveat in interpreting the results in these studies is that the insulin levels in their hyper-insulinemia conditions were potentially so high that glucose oxidation flux was approaching the whole-body oxidative capacity. Therefore, it is possible that their observed faster increase in glucose storage than oxidation was due to the physical upper bound in energy expenditure, instead of active regulation from insulin. This is even acknowledged as a finding in multiple studies^48,50^. Also of note, key experiments in some of these studies were conducted under hyperglycemia as well as hyper-insulinemia, making definitive conclusions regarding insulin action unattainable^48,49^. Taken together, these existing results cast doubt on the view that insulin acts as an anabolic hormone for glucose storage.

In this study, we applied our modern stable isotope-based flux technology to systematically examine how insulin regulates the storage of all major circulating nutrient classes *in vivo*^52^. Specifically, we integrated isotope tracer infusion, mass spectrometry, and stable isotope gas analyzer measurement to quantify oxidation and storage fluxes of circulating nutrients under various conditions of elevated insulin levels. We validated key flux results using genetic and pharmacological approaches. Strikingly, our results demonstrate that while insulin has clear anti-catabolic action on nutrient stores, it shows no anabolic action on them.

## Insulin promotes glucose uptake but has no preference for glucose storage or oxidation

To investigate how insulin affects the storage of circulating nutrients, we first used a stable isotope gas analyzer-based method we developed previously^52^ to determine how much of a nutrient is stored or oxidized at the whole-body level. In this method, we inject mice with a bolus of a ^13^C labeled tracer intravenously and monitor the ^13^CO_2_ that is produced through oxidation of the tracer over time with a stable isotope gas analyzer (Figure 1a). Figure 1b shows the instantaneous ^13^CO_2_ production from ^13^C-glucose injection (upper panel) and the corresponding cumulative ^13^CO_2_ produced divided by the injected ^13^C amount (lower panel). The plateau of the cumulative curve reflects the fraction of glucose carbon atoms that are recovered as CO_2_. This CO_2_ recovery measurement, however, is an underestimate of the true fraction of oxidation (f_ox_) for glucose, as a portion of CO_2_ produced from glucose oxidation is used by carboxylation reactions in pathways such as the urea cycle and gluconeogenesis before it can be exhaled. The extent of this loss of CO_2_ can be experimentally obtained by administering ^13^C-bicarbonate to mice and monitoring the ^13^CO_2_ recovery in exhaled CO_2_. Subsequently, the glucose f_ox_ is calculated by dividing CO_2_ recovery from glucose by CO_2_ recovery from bicarbonate. The fraction of glucose that is stored (f_store_) is simply equal to 1 - f_ox_. With this setup, we set out to test how insulin affects glucose storage by measuring glucose f_ox_ under insulin tolerance tests (ITT) and glucose tolerance tests (GTT) where insulin levels are elevated. For these experimental conditions, we administered a bolus of glucose intraperitoneally or insulin intravenously, and simultaneously a small amount of ^13^C-glucose intravenously. Surprisingly, there was no change in the f_ox_ of glucose between the control group and the GTT or ITT (Figure 1c) group, suggesting insulin action did not promote the storage of glucose preferentially over oxidation.

**Figure 1.**
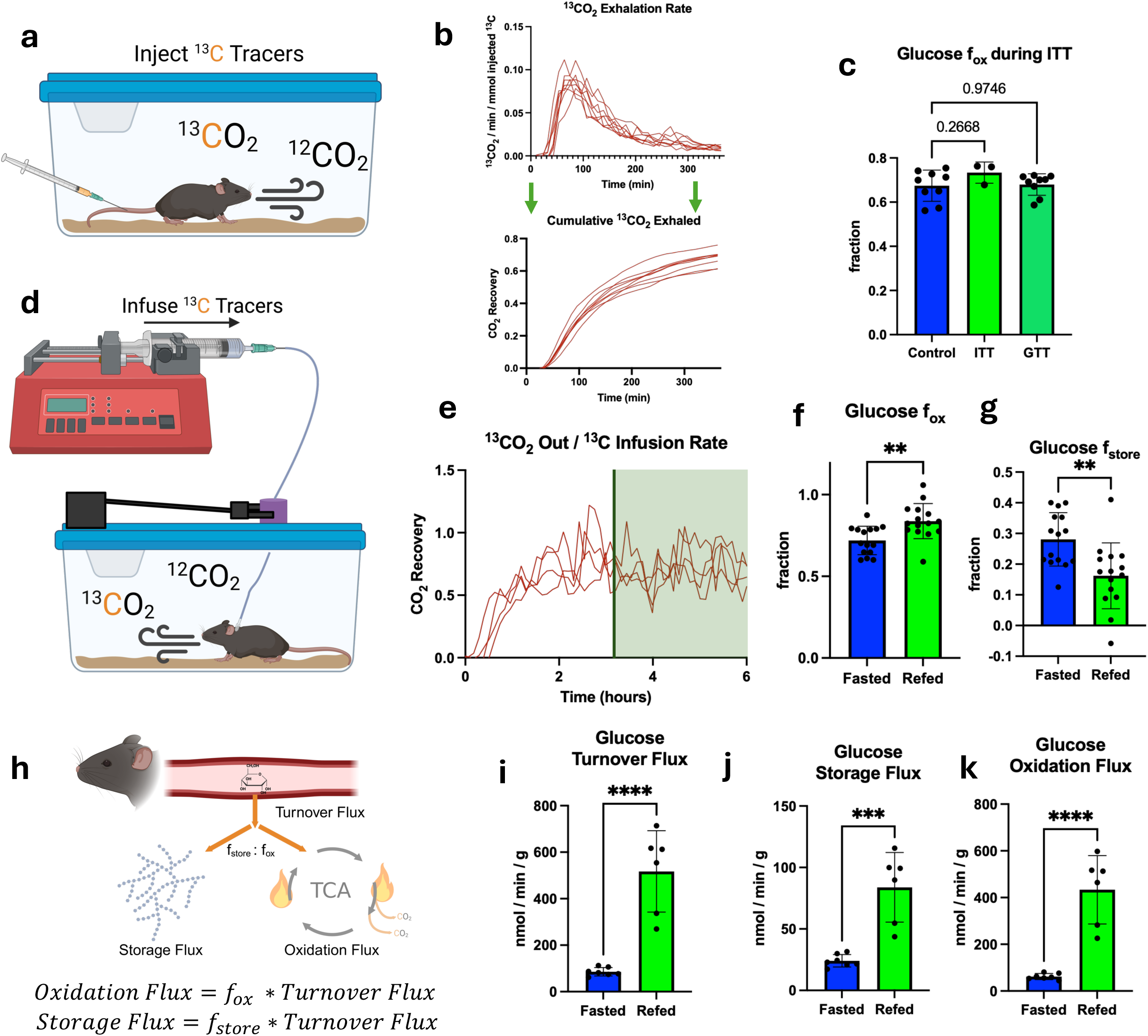
Increase in glucose storage flux is driven by glucose uptake rather than partition between oxidation and storage. **a**, Illustration of bolus I.V. injection of ^13^C-nutrient into mice and the production of ^13^CO_2_ and CO_2_, the ratio of which is measured by the stable isotope gas analyzer. **b**, Instantaneous production rate of ^13^CO_2_ by mice after a bolus I.V. Injection of ^13^C-glucose (upper panel), and accumulative curve of the same data normalized to the total ^13^C atoms injected (lower panel). **c**, f_ox_ of glucose for mice injected with insulin (N=3) for ITT, glucose for GTT (N=9) or saline as control (N=9). **d**, Illustration of continuous infusion of ^13^C-nutrient to mice with the production of ^13^CO_2_ and CO_2_, the ratio of which is measured by the stable gas isotope analyzer. **e**, Representative data of instantaneous ^13^CO_2_ production rate divided by the ^13^C infusion rate, the plateau (shaded area) of which reflects the recovery of traced nutrient in the form of CO_2_. **f**, f_ox_ and **g,** f_store_ of glucose in the fasted and refed state. N=15. **h**, Illustration of the turnover flux, f_ox_, and f_store_, and calculations of storage flux and oxidation flux of glucose. **i**, Turnover flux, **j**, storage flux, and **k,** oxidation flux of glucose in the fasted (N=7) and refed state (N=6). In all figures, data are shown as mean±SD. Significance is represented as *p < 0.05, **p < 0.01, and ***p < 0.001, ****p < 0.0001, determined by two tailed student’s t-test.

Next, we turned to the fed state where insulin is physiologically elevated. For this, we used a refeeding strategy where mice were first fasted in daytime and then provided food at the start of the nighttime. Daytime fasted mice with basal insulin levels were used as the control group. For these conditions, we employed a continuous tracer infusion setup (Figure 1d), where f_ox_ is equal to the steady state ^13^CO_2_ production rate divided by the infusion rate of ^13^C atoms from our tracer nutrient, normalized to the CO_2_ recovery from bicarbonate (Figure 1e). Compared to the bolus method described above, this method additionally allows determination of the turnover flux for the infused nutrient, which is useful for obtaining the storage or oxidation flux, explained later. Using this method, we measured glucose f_ox_ and f_store_ in the fasted and refed conditions. Consistent with the GTT and ITT results but again against our expectation that insulin promotes glucose storage, we observed no increase in partition of glucose being stored in the refed state, with even a small elevation in glucose f_ox_ (Figure 1f) and therefore a small reduction in glucose f_store_ (Figure 1g). This result demonstrates insulin’s inability to change the partition of glucose disposal to favor glucose storage. This conclusion is further supported by similar f_ox_ and f_store_ results between day and night for mice ad libitum (Figure S1a,b).

Insulin’s inability to increase the partition of glucose that is stored does not contradict its overall effect of increasing glucose storage. This is because storage flux is also influenced by glucose uptake, which is elevated by insulin (Figure 1h). Using the infusion setup, we can measure the turnover flux of glucose^53,54^, which at steady state is equal to the rate of clearance from circulation or the rate of total tissue glucose uptake. Glucose turnover flux was unsurprisingly elevated in the refed state through dietary carbohydrate intake (Figure 1i). With the turnover flux, f_ox_ and f_store_, we can calculate glucose’s storage and oxidation fluxes. This dramatic increase in turnover flux translated into clear increase of glucose storage flux in the refed state (Figure 1j), with an even more dramatic increase in the oxidation flux of glucose (Figure 1k) at the same time. Thus, the elevation of glucose storage in the fed state is only due to insulin’s upregulation of glucose uptake and not from insulin promoting glucose storage over oxidation, contradictory to its perceived role as an anabolic hormone.

To further validate this conclusion, we next measured the incorporation of labeled glucose into stores using a 3-hour infusion of labeled glucose during the fasted and refed states. Importantly, the same infusion rate was used between the two states so that the amount of labeled glucose converted into stores will inform how glucose partition into storage changes between the two states. When tissue stores for glucose were hydrolyzed into glucose monomers, we observed a clear increase in unlabeled glucose in the fed state for muscle and liver samples, indicating increased net glucose stores in these tissues (Figure S1c-e). However, the incorporation of labeled glucose was not significantly elevated in any tissue in the refed state, meaning the partition of glucose that was stored in these tissues was not elevated by feeding (Figure S1f-h). Thus, consistent with the ^13^CO_2_ measurements, this result shows that there is an increase in the overall storage flux of glucose in the fed state without elevating the partition of glucose being stored.

Although feeding is the most physiologically relevant experimental approach for insulin elevation, it is not a strictly controlled condition as there are many changes, such as gut hormones and food-derived metabolites in circulation. Therefore, we next moved to use the gold standard experimental approach for elevating insulin levels, the hyper-insulinemic euglycemic clamp. In this approach, mice are infused with a high dose of insulin, along with a large amount of unlabeled glucose to maintain glycemia and a trace amount of ^13^C glucose to determine fluxes (Figure 2a). The clamp setup provides a much more controlled condition where insulin levels are elevated while glycemia is maintained (Figure S2a,b). Under this condition, we measured an unsurprising increase in the consumption flux of glucose (Figure 2b) but observed no change in the f_ox_ of glucose (Figure 2c), leading to a proportional increase in oxidation and storage (Figure 2d,e). Thus, under a more controlled setting, insulin’s regulation of glucose utilization lies at the point of uptake with no control of the downstream fate towards storage or oxidation. I.e., insulin increases glucose utilization with no catabolic or anabolic preference. Interestingly, the whole-body elevation of glucose oxidation under glucose clamp was accompanied by a near-uniform increase in preference for utilization of glucose carbons for energy metabolism across all tissues, except for the brain (Figure S2d). This is surprising given the heterogenous insulin responsiveness of tissues to take up glucose, but consistent with the recently established view that glucose is oxidized via circulating lactate^54^.

**Figure 2.**
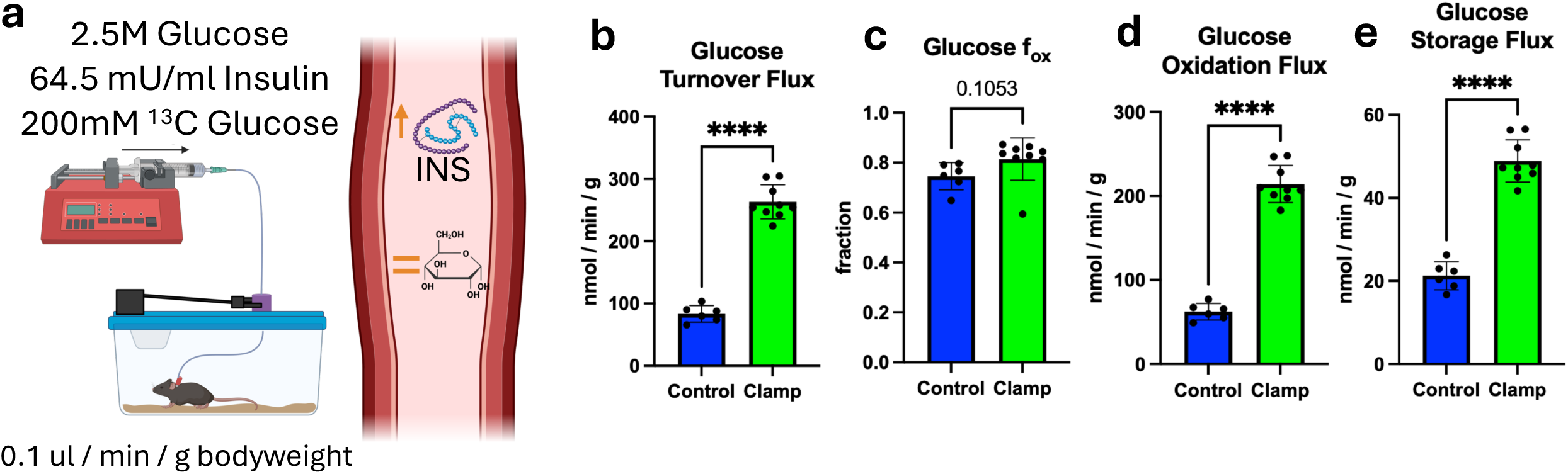
Elevated glucose turnover flux but unchanged glucose oxidation-storage partition under the hyper-insulinemic euglycemic clamp. **a**, Schematic depicting the conditions for our hyper-insulinemic euglycemic clamp. **b**, Turnover flux, **c**, f_ox_, **d**, oxidation flux, **e**, and storage flux of glucose under control (N=6) and clamp (N=9) conditions. In all figures, data are shown as mean±SD. Significance is represented as *p < 0.05, **p < 0.01, and ***p < 0.001, ****p < 0.0001, determined by two tailed student’s t-test.

Our data shows that insulin does not exert a preferential anabolic effect on glucose, however, insulin’s effects on the degradation (or catabolism) of glucose stores was evident in our data. In the clamp condition, we measured that the endogenous glucose production flux was dramatically reduced, even lower than the glycogenolysis flux in the control condition (Figure S2c), demonstrating clear suppression of glycogenolysis by insulin. Thus, insulin’s action on glucose stores is not anabolic but anti-catabolic.

## Insulin inhibits lipolysis without promoting the storage of either fatty acids or triglycerides

We next expanded our analysis of insulin action to fatty acids and aimed to quantify storage of circulating free fatty acids (FFA) upon insulin stimulation. For this, we first used the glucose clamp to elevate insulin. Under the clamp, we measured a reduction in the turnover flux of palmitate, which is equal to its production flux at steady state, indicating a strong inhibition of systemic lipolysis by insulin (Figure 3a). Consistently, levels of circulating fatty acids including palmitate were significantly deceased under the clamp condition (Figure S3a-c). Since fatty acids levels can impact the partition of fatty acids stored versus oxidized, this complicates data interpretation for testing insulin’s action on fatty acid storage. Specifically, reduced levels of fatty acids in a condition of maintained glycemia lead to less preference of fatty acids for oxidation, due to the phenomenon of competitive catabolism^55,56^. Indeed, we found that palmitate f_ox_ was significantly suppressed in the clamp condition and the f_store_ was therefore significantly increased (Figure 3 b,c). In terms of absolute fluxes, the oxidation flux of palmitate was dramatically reduced (Figure 3d) and the storage flux was not significantly changed (Figure 3e). Thus, while the overall effect was an increased preference toward palmitate storage, the regular glucose clamp setup cannot delineate insulin’s direct actions from those caused by changes in substrate levels.

**Figure 3.**
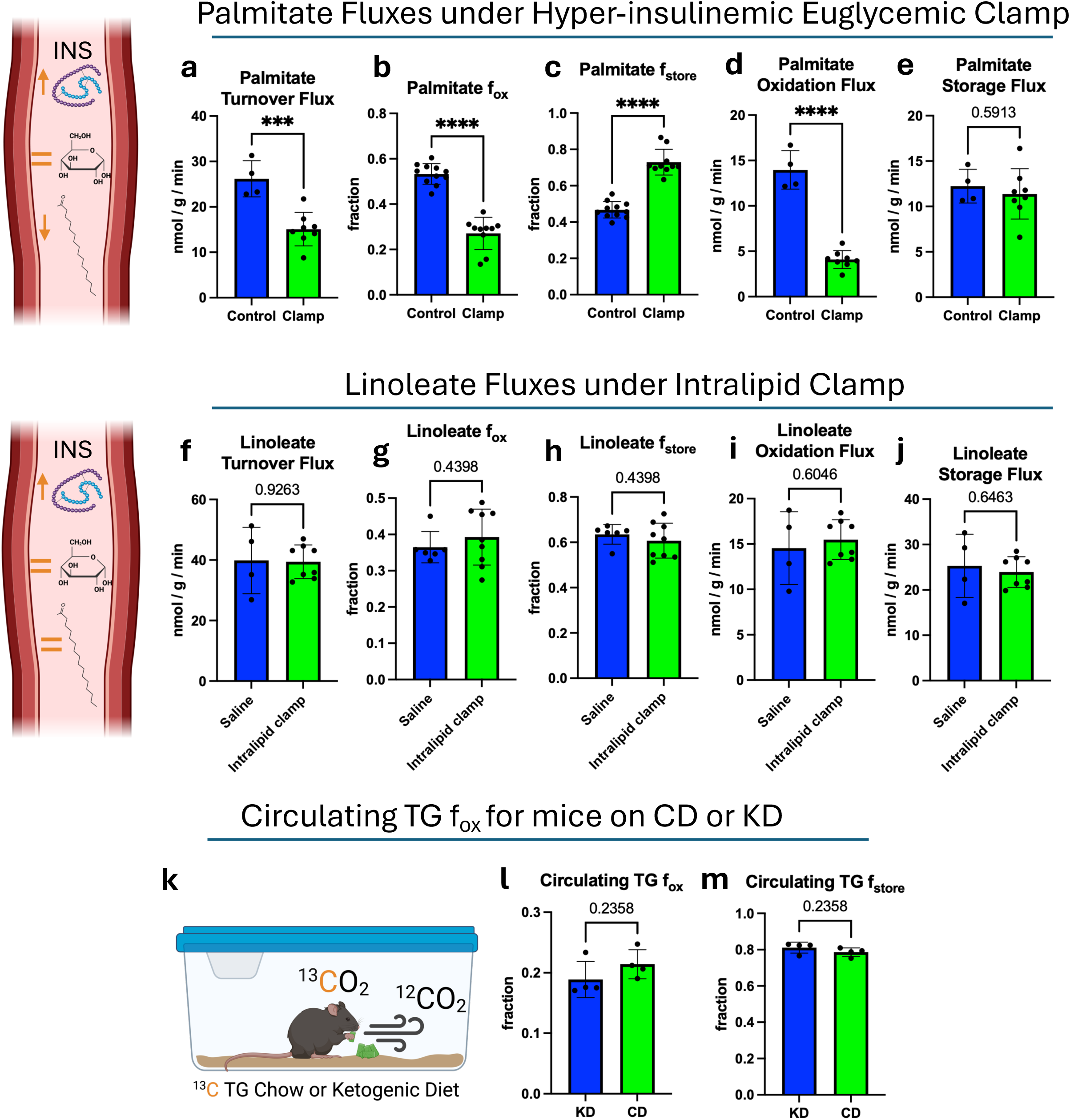
Insulin does not upregulate storage of circulating fatty acids or triglycerides. **a**, Palmitate turnover flux under control (N=4) and clamp condition (N=8). **b**, Palmitate f_ox_, **c**, f_store_ under control (N=11) and clamp condition (N=10). **d**, Palmitate oxidation, **e**, and storage flux under control (N=4) and clamp condition (N=8). **f**, Linoleate turnover flux under control (N=4) and intralipid clamp condition (N=8). **g**, Linoleate f_ox_, **h**, f_store_ under control (N=6) and intralipid clamp (N=9). **i**, Linoleate oxidation, **j**, and storage flux under control (N=4) and intralipid clamp (N=8). **k**, Schematic depicting dietary triglycerides (TG) tracing into CO_2_. **l**, f_ox_ and, **m**, f_store_ of circulating TG (N=4). In all figures, data are shown as mean±SD. Significance is represented as *p < 0.05, **p < 0.01, and ***p < 0.001, ****p < 0.0001, determined by two tailed student’s t-test.

To overcome this problem, we implemented a modified version of the clamp strategy wherein we co-administered intralipid along with glucose and insulin (Figure S3d). The co-infusion of intralipid prevented decreases in the levels of circulating FFAs, with maintained levels of palmitate and oleate and elevated levels of linoleate under the clamp condition (Figure S3e-g). Here, with insulin levels elevated and with fatty acid levels restored, we measured no change in the turnover flux of linoleate from the control condition (Figure 3f) and did not see changes in the f_ox_ or f_store_ of linoleate (Figure 3g,h). Consequently, there was no change in the storage flux (or oxidation flux) of linoleate under different insulin levels (Figure 3i,j). Thus, insulin does not promote the storage of circulating fatty acids.

In addition to FFAs, circulating triglycerides are another form of fat that can be stored in tissues or oxidized by tissues for energy. We thus aimed to determine how insulin affects their storage using mice fed either a chow diet or a ketogenic diet, as only the chow diet stimulates insulin release (Figure S3h) For this, we quantified the f_ox_ and f_store_ of circulating triglycerides using a dietary tracing method, as dietary triglycerides must enter circulation to be taken up by tissues. In this method, we feed mice custom diets containing a ^13^C labeled triglyceride tracer. Similar to the bolus f_ox_ method (Figure 1a), we monitor the ^13^CO_2_ exhaled from the mice (Figure 3k) and calculate the f_ox_ by dividing the total ^13^CO_2_ exhaled by the amount of ^13^C consumed by the mice, further normalized by the CO_2_ recovery from bicarbonate. With this method, we quantified the f_ox_ and f_store_ of circulating triglycerides for mice on a ketogenic diet and a chow diet. Our results showed that insulin has no effect on the partition of circulating triglycerides that are stored or oxidized (Figure 3l,m). Thus, insulin does not play a role in the storage of circulating triglycerides.

## Insulin inhibits proteolysis but does not promote protein synthesis

Next, we moved to quantify insulin’s effects on the third major category of circulating nutrients, amino acids. We first used the clamp setup and quantified the turnover flux, f_ox_ and f_store_ for the amino acid valine. Under the clamp condition, we observed a decrease in valine’s turnover flux (Figure 4a) with no change in the f_ox_ or f_store_ (Figure 4b,c), leading to reduced oxidation and storage fluxes (Figure 4d,e). As protein is the main store for amino acids, this means that despite elevated insulin levels in the clamp protein synthesis was not increased. Similar to fatty acids, however, the clamp condition significantly decreased levels of circulating amino acids by inhibiting proteolysis (Figure S4a). Thus, to eliminate the variable of amino acids levels, we needed conditions where amino acid levels do not decrease with elevated insulin levels. For this, we turned to the refeeding strategy for insulin stimulation as this condition elevates insulin and amino acid levels in circulation (Figure S4b). From fasted to refed state, valine turnover flux doubled (Figure 4f). However, its f_ox_ also doubled, with f_store_ conversely decreasing (Figure 4g,h). The resulting valine oxidation flux was dramatically increased in the refed state but with no elevation in the storage flux (Figure 4i,j), supporting the lack of insulin action on storage. The increase in f_ox_ and decrease in f_store_ in the fed state was replicated in ad libitum fed mice (Figure S4c,d). Similar results were obtained for another amino acid, tryptophan (Figure S4e-i), showing that this result is more generally applicable than just to one amino acid. Thus, insulin does not promote storage of amino acids into protein.

**Figure 4.**
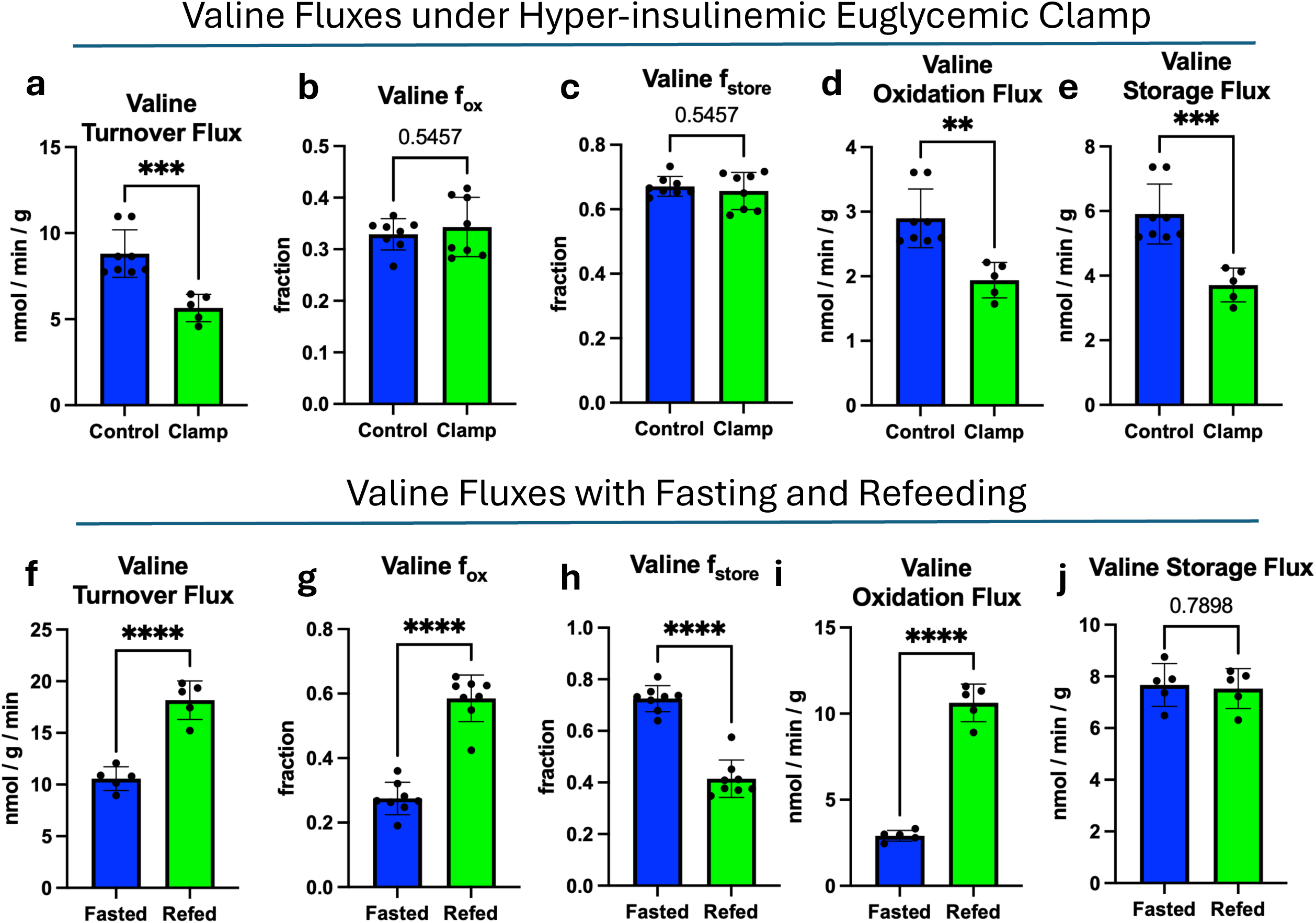
Insulin does not upregulate storage of valine under either glucose clamp or refed conditions. **a**, Valine turnover flux under control (N=8) and clamp (N=5). **b**, Valine f_ox_ and, **c**, f_store_ under control (N=8) and clamp (N=8). **d**, Valine oxidation and **e**, storage flux under control (N=8) and clamp (N=5). **f**, Valine turnover flux under fasted (N=5) and refed conditions (N=5). **g**, Valine f_ox_ and, **h**, f_store_ under fasted (N=8) and refed (N=8) conditions. **i**, Valine oxidation and, **j**, storage fluxes under fasted and refed conditions. Valine storage flux under fasted (N=5) and refed conditions (N=5). In all figures, data are shown as mean±SD. Significance is represented as *p < 0.05, **p < 0.01, and ***p < 0.001, ****p < 0.0001, determined by two tailed student’s t-test.

This result is very surprising given the well-established mechanistic link from insulin to protein synthesis. We therefore aimed to validate these findings by testing if this link was important for amino acid storage in *in vivo* physiological settings. This link is mediated by the AKT-mTORC1 axis, as shown in Figure 5a. If insulin signaling promotes protein synthesis, there should be a decrease in amino acid storage upon mTORC1 inhibition. Therefore, we quantified the turnover flux, f_ox_ and f_store_ for valine in order to quantify the storage flux in refed mice that were treated with rapamycin. To our surprise, there was a small but significant increase in the turnover flux of valine in the rapamycin treated group (Figure 5b). This could be due to the lack of inhibition from mTORC1 on proteolytic/autophagic processes^57-61^. More importantly for our main question, however, there was no change in the f_ox_ of valine with rapamycin treatment (Figure 5c), pointing to a lack of mTORC1 control over valine storage. In other words, the disconnection of mTORC1 from insulin action does not lead to decreased amino acid storage. Instead, it increased amino acid storage, which can be explained by mTORC1’s action on the release of amino acids into circulation (Figure 5d,e).

**Figure 5.**
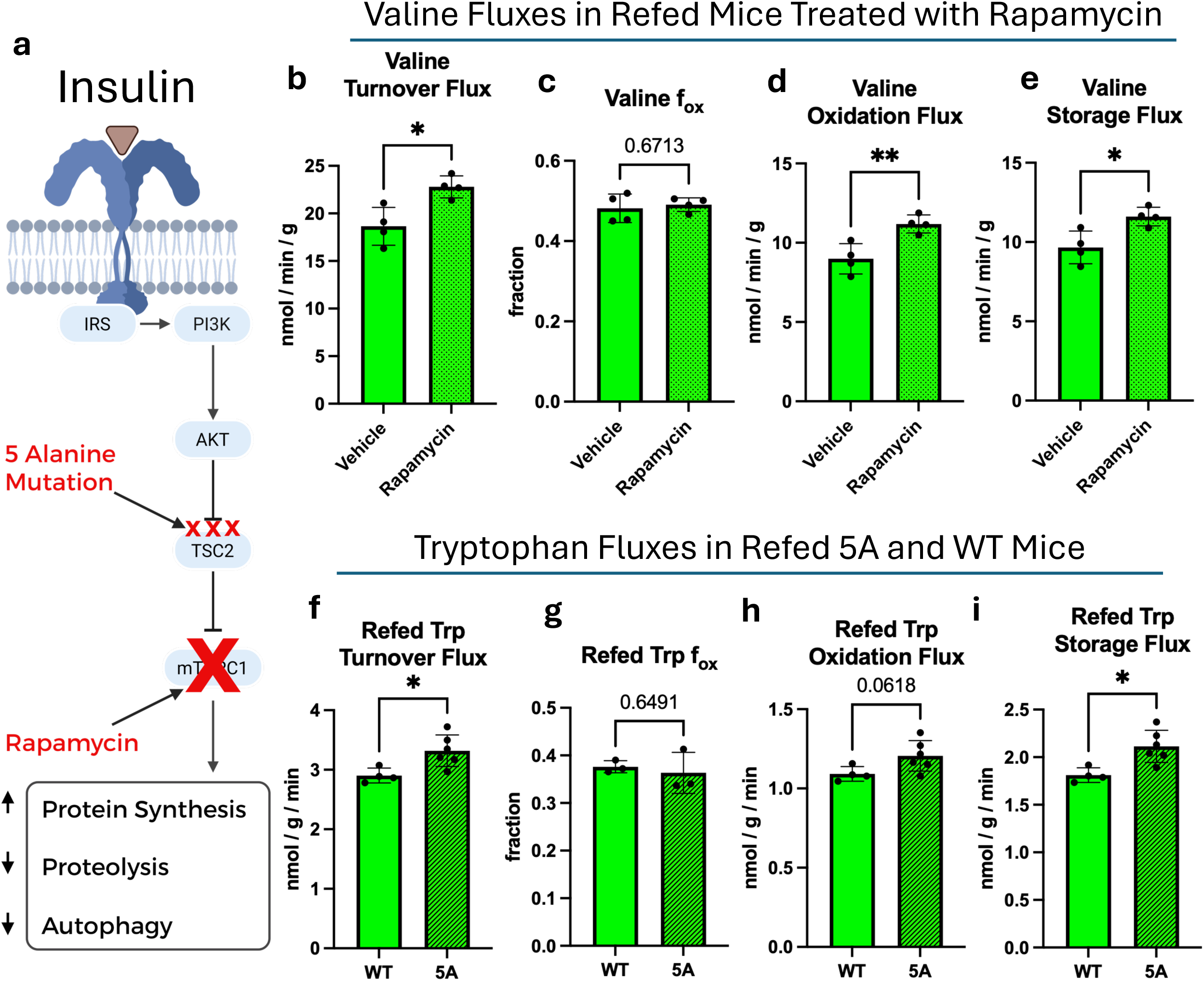
Insulin signaling ablation does not decrease the storage of amino acids. **a**, Illustration of insulin signaling to mTROC1 with the targets of rapamycin and 5A mutation indicated. **b**, Valine turnover flux, **c**, f_ox,_ **d**, oxidation flux, and, **e**, storage flux under refed conditions with rapamycin treatment (N=4). **f**, Tryptophan turnover flux under refed conditions in WT (N=4) and 5A (N=6) mice. **g**, Tryptophan f_ox_ under refed conditions in WT (N=3) and 5A (N=3) mice. **h**, Tryptophan oxidation and, **i**, storage fluxes under refed conditions in WT (N=4) and 5A (N=6) mice. In all figures, data are shown as mean±SD. Significance is represented as *p < 0.05, **p < 0.01, and ***p < 0.001, ****p < 0.0001, determined by two tailed student’s t-test.

**Figure 6.**
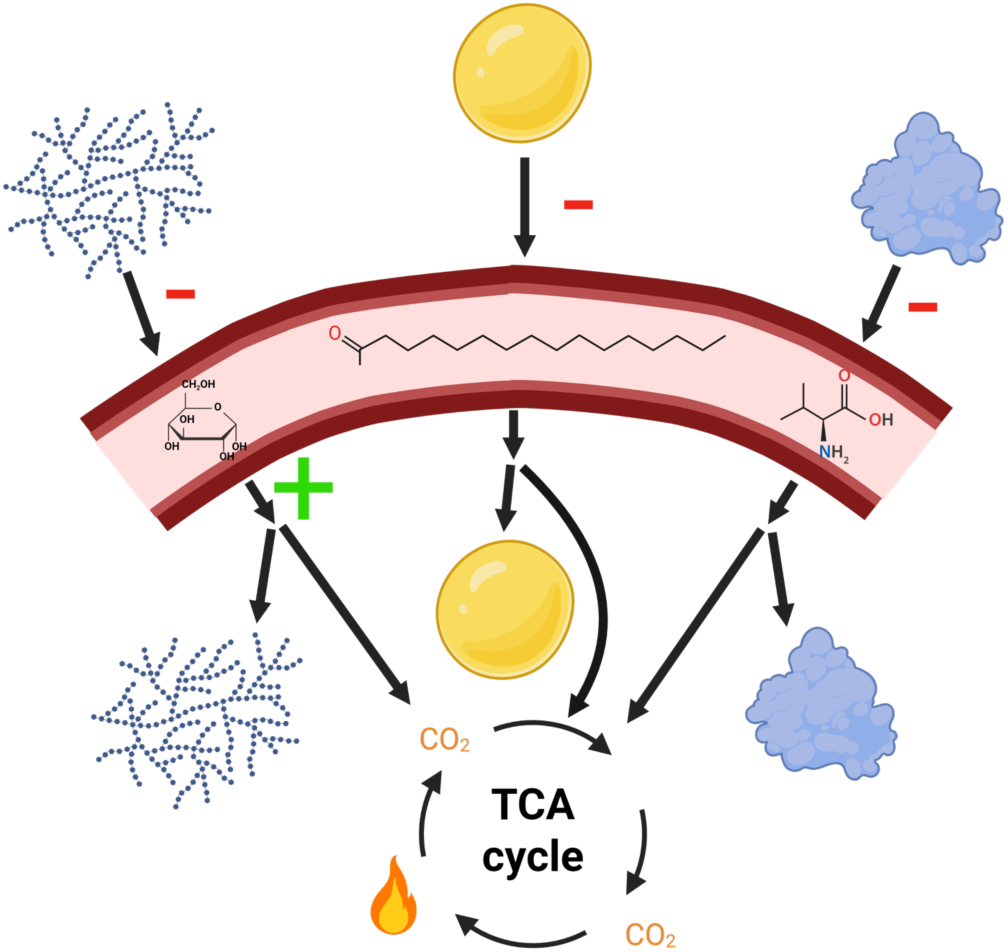
Proposed view of insulin action on nutrient stores: insulin is anti-catabolic and lacks direct control over anabolic processes.

While rapamycin treatment does block insulin-stimulated mTORC1 effects, it also ablates mTORC1’s basal effects and interactions with other signaling pathways (e.g., AMPK). Therefore, we next aimed to specifically disconnect the input from insulin to mTORC1 (Figure 5a). For this, we used mice that express a mutant form of TSC2 with 5 amino acid residues mutated to alanine (TSC 5A mice). This mutant TSC2 is unable to be phosphorylated by AKT and thus cannot be activated by the insulin receptor^62-64^ (S5e). Under fasting conditions, there was no change in the turnover flux, f_ox_, or the oxidation and storage flux of amino acids as there is no insulin elevation in fasting (Figure S5a-d). However, in fed state, the mutant mice displayed a very similar phenotype to the rapamycin treated mice (Figure 5f-i), with a slight increase in both oxidation and storage fluxes driven by the increased turnover flux of amino acids. Thus, disrupting signaling through the AKT-mTORC1 axis did not reduce protein synthesis, demonstrating that insulin does not promote protein synthesis under *in vivo* physiological settings.

## Discussion

Taken together our data paints a picture that contradicts the current view of insulin’s action. Despite the lack of strong support from functional studies, this textbook view presents insulin as an anabolic hormone, signaling to increased storage of postprandial glucose, amino acids, and FFAs. When we tested this anabolism-centric view in a systematic manner to comprehensively interrogate the utilization of all major classes of energy nutrients upon insulin stimulation, the results indicated the opposite. We saw that insulin’s predominant role is increasing the uptake of circulating glucose, with no preference for storing said glucose. We saw insulin has no effect on the fates of FFAs when their levels are properly controlled for, and that insulin plays no role in amino acid storage as protein. Insulin does, however, exert strong regulations over the breakdown of major nutrient stores, inhibiting glycogenolysis, lipolysis, and proteolysis (Figure 5). Thus, while insulin promotes net accumulation of nutrient stores, it does so by inhibiting degradation of them rather than promoting their synthesis.

While past functional studies of insulin actions are in general agreement with our results for storage of amino acids and fatty acids, they do contradict ours for glucose storage. A series of human studies using the glucose clamp setup showed much faster increase of glucose storage than oxidation with increasing insulin levels^48-51^, while we found no such preference. There are two possible reasons for this discrepancy. First, those studies could have hit the “oxidative ceiling” for glucose, which occurs when insulin levels are so high that the body burns exclusively glucose (with no capacity to burn fatty acids) for its energy; In other words, this state has a RER close to 1. Beyond this point, any increase of insulin levels cannot further increase glucose oxidation and can only increase glucose storage. Indeed, as shown in Thiebaud et al^50^, fatty acid oxidation flux quickly approached zero when insulin levels were increased, indicating the study was probing conditions at or close to the oxidative ceiling for glucose. Our study picked an insulin concentration for our clamp experiments that fell within the range for physiological feeding and reflected a similar overall glucose disposal as this fed state. More importantly, we operated at a regime away from the oxidative ceiling, with RER equal to ∼0.9 during refeeding and ∼0.93 under the clamp condition. Second, our modern flux methods allow for direct carbon tracing from our nutrient of interest instead of using RER to estimate these values (commonly used for glucose oxidation measurements in the past). RER, beyond being an indirect measure using bulk CO_2_ and O_2_ values, models only two nutrients, carbohydrates and fatty acids. It therefore does not fully capture different metabolite responses and interactions in these conditions, despite efforts to correct for amino acid oxidation using urinary nitrogen excretion. In sum, by using direct measurement methods in physiological conditions, our work produces results that more likely reflect insulin’s true physiological actions.

Overall, our data point to an obvious disconnect between mechanistic studies of insulin signaling and the functional readout of how the hormone is acting in the body. More generally, our work argues for more functional testing of different endocrine hormones in the future, beyond their downstream signaling pathways, to understand how these hormones functionally change metabolism in the body. Often mechanistic studies lack functional readouts or pick specific contexts that are biased to make their result have more impact than they normally would. Over time, these results are over-extrapolated and eventually become the basis to explain broad physiological phenomena that they were never properly tested in. Indeed, we have already seen examples where half of a century after the discovery of a vital signal (in this case the phosphorylation of GS^2^) it is discovered that functionally these signals are dispensable for regulating the pathways that they were postulated to control^5,6,47^. The potential dispensability of mechanistic links is also evident in recent studies that avoid complex insulin signaling in modeling but have strong predictive capabilities^65,66^. Thus, the physiological actions of major hormones and regulators need to be quantified and properly understood to build real predictive models for how metabolism is functioning.

## Materials and Methods

### Mouse

All mouse work followed protocols approved by the Institutional Animal Care and Use Committee of Harvard Medical Area. The animals were housed on a normal light cycle (7 AM to 7 PM) and were 12-20 weeks old when used in experiment. The wild type C57BL/6J and TSC2-5A mice were fed with standard chow (PicoLab Mouse Diet 5053). TSC2-5A were generated as described in Cormerais et al^62^. For studies comparing mice fed on different diets, a custom ketogenic diet (D10070801) and its low-fat control diet (D21072212) purchased from Research Diets were used. Both diets contain 10% calories from protein, with the rest of the ketogenic diet’s calories being fat. The control diet contains 69% calories from carbohydrates and 21% calories from fat. Protein source was Casine protein, carbohydrate sources were corn starch and Maltodextrin10, and fat sources were soybean oil and cocoa butter. The content of all micronutrients is the same between the two diets.

For fasting condition measurements, mice were transferred to a clean cage without food starting at 8:30 AM and measurements were taken from 5:30-6:30 PM. For refed condition measurements, food was added back around 6:30-7:00 PM and measurements were done around 8:30-9:30 PM.

For rapamycin treatment, rapamycin was prepared in 100% ethanol before being resuspended 1:10 in a buffer composed of 90% 1×PBS, 5% PEG200, and 5% tween80. Rapamycin was administered at 2mg/kg I.P in a 200ul bolus.

### Isotope tracer infusion

For *in vivo* tracer infusion, under isoflurane-based anesthesia and aseptic conditions, a jugular vein catheter was inserted into the right jugular vein. The catheter was then tunneled subcutaneously to the back of the interscapular area and connected to a single-channel vascular access button (VAB). To maintain patency, a lock solution composed of 50% glycerol in saline, with 200 U heparin/mL was administered through the VAB. After surgery, 50 μL of 0.5 mg/mL analgesic buprenorphine (extended release) per 25 g body weight was subcutaneously injected to the right flank. The animal was allowed to recover from surgery for at least a week before use in experiment.

Before the infusion, the glycerol lock solution was removed from the catheter, and the catheter was then flushed with 100 μL of sterile saline. The infusion line is then connected to the access button on the back of the mouse; this leads to the counterbalance arm that allows for free movement throughout the cage. The tether is connected to our infusion pump where we set the rate for the infusion. Stable isotope tracers were prepared in saline before being filtered. Fatty acid tracers specifically were complexed with bovine serum albumin at a molar ratio of 6:1 in order to increase their solubility and accessibility. For infusions that required blood collection for metabolomics or blood glucose measurements, blood was collected via tail snip. Blood was collected for fasting at 6:30-7:00, refeeding 8:30-9:00, and 5 hours after the start of glucose clamp. The blood was collected in a Microvette tube containing a clotting activator on ice. This blood was then spun at 10,000xg for 10 mins and the serum was then frozen at -80°C. After the infusion the catheters were then flushed with sterile saline and 20 μL of the lock solution was added back and the mice were returned to their cages.

### ^13^CO_2_ measurement

Bolus ^13^CO_2_ measurements were done via tail vein injection for glucose and insulin tolerance tests. Mice were fasted in a fresh cage for 4 hours before injection. Under isoflurane, administered with 200 μL of tracer solution via tail vein injection. For glucose tolerance test, mice were first injected with 1g glucose per kilogram bodyweight interperitoneally and for insulin tolerance test, mice were administered 1mU/g along with the stable isotope tracer, intravenously. After these mice are quickly transferred into a metabolic cage that is equipped with a stable isotope gas analyzer (Promethion, Sable Systems International, NV). Expired ^13^CO_2_ and metabolic cage parameters including air flow, oxygen, and CO_2_ were monitored for another 6 hours without food access.

For infusion-based ^13^CO_2_ measurements, catheterized mice were used in the same way described in the previous sections and the same parameters were collected over the course of the infusion. Expired ^13^CO_2_ and metabolic parameters including air flow, oxygen and CO_2_ were collected during the entire time of recording. Data collected from 5:30-6:30 PM (fasting), 8:00-9:00 PM (refeeding), and the final hour of the clamp (clamp condition) were used for the f_ox_ calculations. Tracer concentrations and infusion rates can be found in Table S1. First column in infus

### Hyper-insulinemia euglycemia clamp

For clamp studies, mice were fasted for 2.5 hours prior to the start of the glucose clamp which lasted for 5 hours. Mice were infused with 2.5M total glucose, along with 64.5mU/ml insulin at a rate of 0.1ul/min/g bodyweight. This concentration was selected after testing showed that euglycemia was maintained during the infusion for the majority of the mice. Mice that did not fall in this range maintained their hypo/hyperglycemia until the end of the infusion at hour 5, therefore all mice that fell outside of euglycemic range (100-180) were excluded from the study. For intralipid infusion, it was found that using 68.75% by volume with 2.5M glucose and 62.9mU/ml Insulin allowed for euglycemia to be maintained while sufficiently elevating FFA levels.

Endogenous glucose production under the glucose clamp was calculated by taking the turnover flux (glucose production flux) and subtracting the rate of exogenous glucose that being infused under clamp. Endogenous glucose production in the non-clamped, saline infused control condition was the same as the glucose turnover flux. Gluconeogenesis and glycogenolysis fluxes in the control condition were estimated by partitioning the glucose turnover flux at a 58:42 ratio, as determined in our previous study^52^.

### Metabolite extraction for LC-MS analysis

For metabolomics of serum samples, 5 μL of serum was added to 95 μL of ice-cold extraction buffer (methanol:acetonitrile:water at 40:40:20 volume ratio). Samples were then vortexed and incubated for one hour on ice before being centrifuged at 21,000xg for 10 min at 4°C. Tissues were snap frozen using a Wollenberger clamp before being pulverized using a Cryomill (Retsch, Newtown, PA) until forming a fine powder. 25 mg of tissue powder was then resuspended in ice-cold extraction buffer (methanol:acetonitrile:water at 40:40:20 volume ratio) at a 25 mg/mL ratio. Samples were vortexed and incubated for one hour on ice, centrifuged at 1000 x *g* for 5 min at 4°C. 500 μL of supernatant was aliquoted into a new tube and centrifuged at 21,000 x *g* for 10 min at 4°C. Supernatant was transferred to an HPLC vial, from which 5 μL were injected into the LC-MS.

### LC-MS analysis

Chromatographic separation was achieved using Vanquish UHPLC (Thermo Scientific, Waltham, MA, USA) and XBridge BEH Amide XP column (2.5 μm, 2.1 mm × 150 mm) with guard column (2.5 μm, 2.1 mm × 5 mm) (Waters, Milford, MA). The mobile phase A was water: acetonitrile 95:5, and the mobile phase B was water: acetonitrile 20:80, with both phases containing 10 mM ammonium acetate and 10 mM ammonium hydroxide. The elution linear gradient was: 0 ∼3 min, 100% B; 3.2 ∼6.2 min, 90% B; 6.5 ∼10.5 min, 80% B; 10.7 ∼13.5 min, 70% B; 13.7 ∼16 min, 45% B; and 16.5 ∼22 min, 100% B, with flow rate of 0.3 mL/min. The autosampler was at 4°C, with the injection volume of 5 μL. Between samples needle wash (methanol: acetonitrile: water at 40: 40: 20) was used. Samples were analyzed using an Orbitrap Exploris™ 480 mass spectrometer (Thermo Fisher Scientific, San Jose, CA) and scanned from 70 to 1000 *m*/*z* with switching polarity. The resolution was 120,000. Metabolites were identified based on accurate mass and retention time using our in-house library and the isotopic labeling was analyzed using EI-Maven (Elucidata). For all isotopic labeling analysis, ^13^C-natural abundance was corrected in R using package AccuCor.^67^

### Measurement of ^13^C glucose storage into tissues

Catheterized mice were infused for 3 hours with 200mM ^13^C-glucose before they were sacrificed, and their tissues were collected using the method described above. 20mg of tissue powder was then measured and added to 250μl of 6M HCl. The samples were then heated at 80°C for 3 hours for hydrolysis. After cooling, 20 μL was taken and dried down using SpeedVac at 4°C, before being resuspended in 100 μL of metabolite extraction buffer. Samples were then transferred to an HPLC vial, from which 5 μL were injected into the LC-MS for metabolomics.

### Immunoblot

The quadriceps were homogenized in RIPA lysis buffer with phosphate inhibitor (Roche, PHOSS-RO) and protease inhibitor cocktail (Roche, 11836153001) using Cryo-Mill with metal bead under cold temperature, lysates were rotated at 4°C for 2–3 hours and frozen at -80°C and thawed to improve solubilization. Samples were then centrifuged at 20,000 x g for 15 minutes at 4°C before protein concentration was determined using BCA protein assay kit (Pierce, 23225). Samples were made to 1.4 μg/ul and then heated at 95°C for 10 minutes in Laemmli sample buffer (Bio-rad, #1610737). Equal amounts of protein were then loaded and run on 4-15%SDS-PAGE gel (Criterion TGX Precast Gel; Bio-Rad, #5671084) and transferred to 0.2-mm nitrocellulose membranes (Bio-rad, #1620112). Membranes were blocked in Tris-buffered saline with 0.1% Tween-20 (TBST) containing 5% non-fat dry milk. Proteins of interest were detected using 1:1000 dilution of the following antibodies, p-AKT (S473; Cell Signaling 4060), pan AKT (Cell Signaling 4691), p-S6 (S240/244; Cell Signaling 2215), S6 (Cell Signaling 2217), 4E-BP1 (Cell Signaling 9644). Secondary IRDye 800CW Goat anti-rabbit antibody (LICOR, 926-32211) used at 1:10,000 of dilution. The signal was detected with Odyssey CLx (Licor).

### Statistical analysis

All statistical analyses for murine data were performed in GraphPad Prism 10. For all analyses, a p-value of <0.05 was considered significant (*p < 0.05, **p < 0.01, and ***p < 0.001, ****p < 0.0001).

## Acknowledgments

The authors thank all current and past members of the Hui lab for their assistance and discussion in the research. We thank Dr. Clement Rosique, Juliya Hsiang, and C’Lannye James for mass spectrometry maintenance, Dr. Madi Cisse and Dr. Samuel Lapp for their assistance with immunoblotting and with rapamycin preparation. This work was supported by NIH grants R56DK148870 (S.T.H.), T32DK128781 (W.D.), and R35CA197459 (B.D.M.). Cartoon illustrations were created using Biorender.com.

## Data availability statement

The data supports the findings of this study are available from the corresponding other upon request.

---

**Figure S1.**
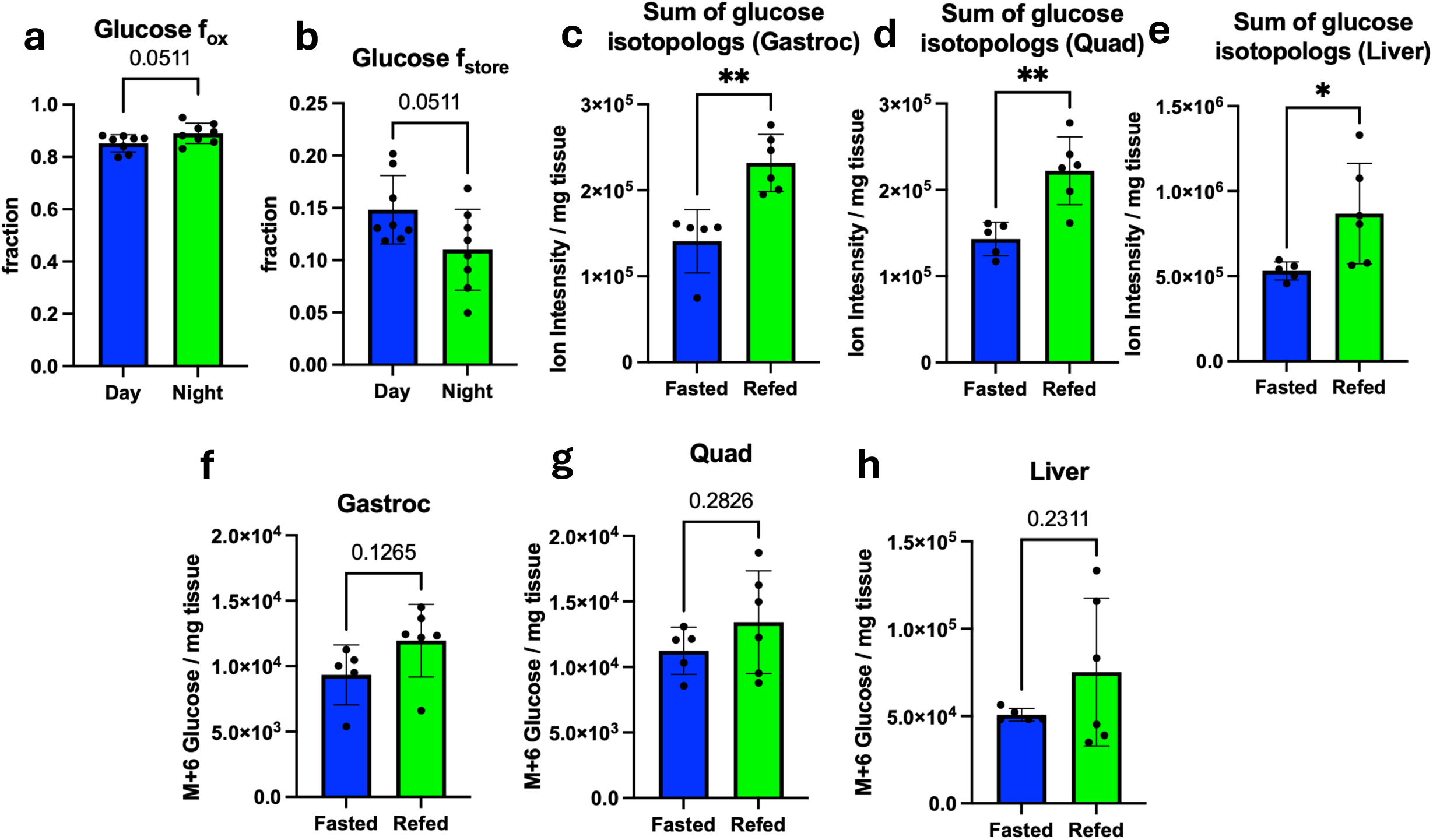
Constant glucose oxidation-storage partition between day and night in mice ad libitum, and unchanged glucose storage into muscle and liver from fasted to refed state. **a**, f_ox_ and **b**, f_store_ of glucose between the 12-hour day and 12-hr night period for mice ad libitum (N=8). **c-e,** Amount of unlabeled glucose measured for hydrolyzed **c**, gastrocnemius, **d**, quadriceps, and **e**, liver samples from fasted or refed mice. **f-h,** Amount of fully labeled glucose measured for hydrolyzed **f**, gastrocnemius, **g**, quadriceps, **h**, liver samples from the same mice. In all figures, data are shown as mean±SD. Significance is represented as *p < 0.05, **p < 0.01, and ***p < 0.001, ****p < 0.0001, determined by two tailed student’s t-test.

**Figure S2.**
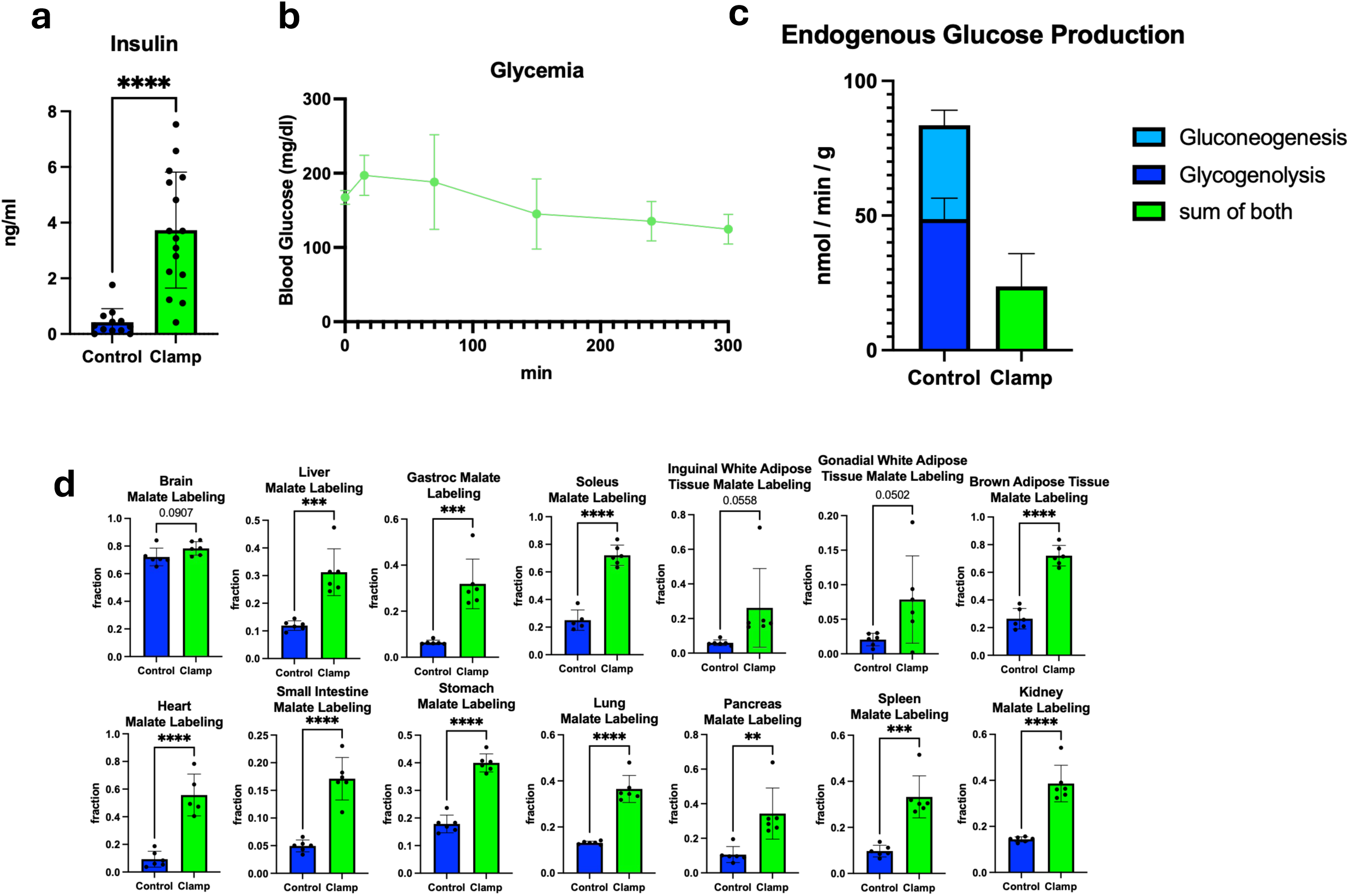
Insulin levels, glycemia, and glucose production and tissue oxidation under the hyper-insulinemic euglycemic clamp. **a**, Insulin levels during saline infusion (N=12) or during clamp (N=16), measured using an ELISA assay. **b**, Glycemia over the course of the hyper-insulinemic euglycemic clamp (N=3). **c**, Endogenous glucose production in the control versus clamp condition (N=6), with gluconeogenesis and glycogenolysis flux also shown in the control condition. **d**, Labeled fraction of malate from glucose in tissues of mice under the control and clamp condition. (N=6). In all figures, data are shown as mean±SD. Significance is represented as *p < 0.05, **p < 0.01, and ***p < 0.001, ****p < 0.0001, determined by two tailed student’s t-test.

**Figure S3.**
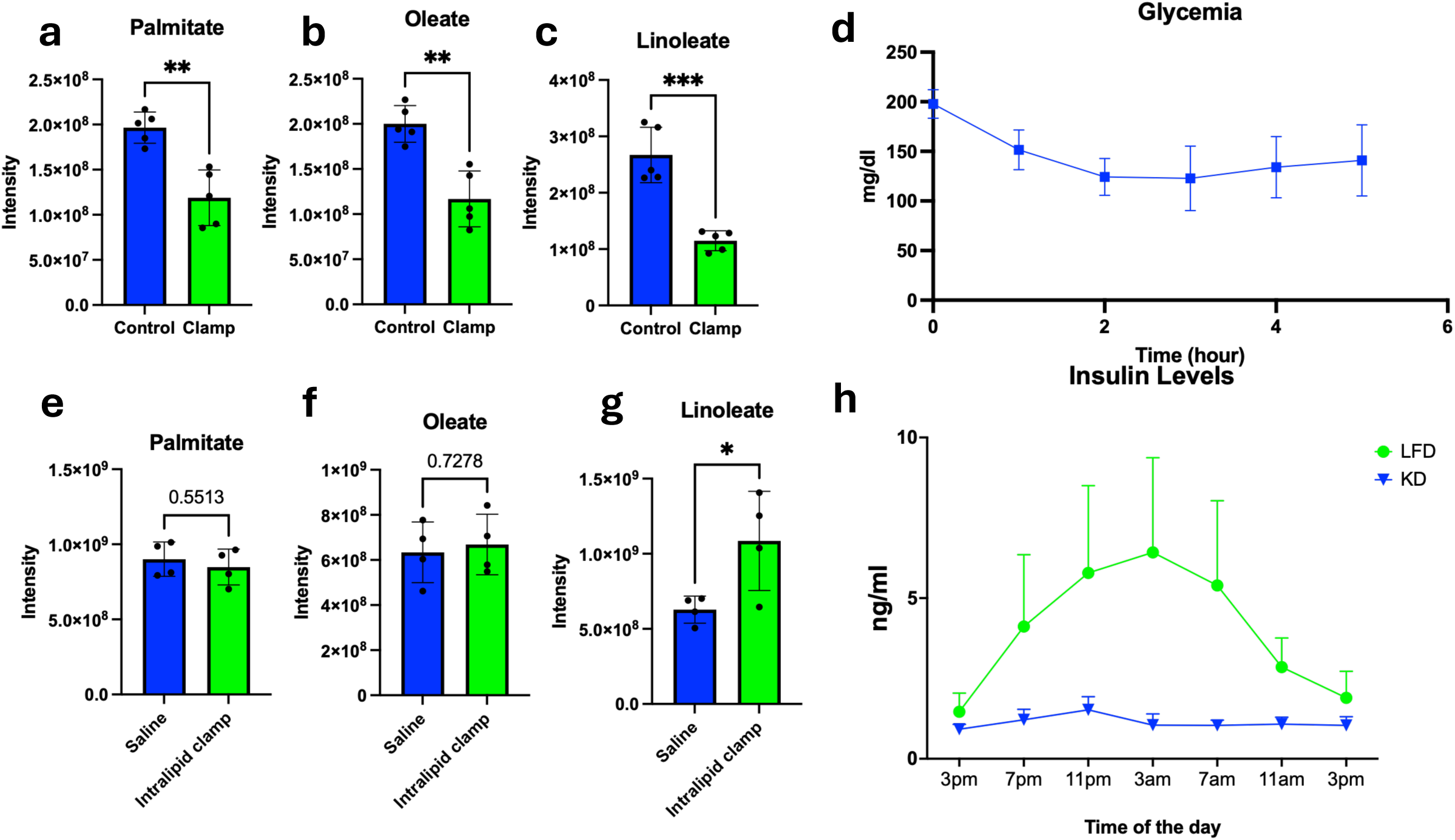
Levels of circulating fatty acids and glucose under different clamp conditions and levels of insulin in mice on different diets. **a-c,** Levels of the three major circulating fatty acids, **a**, palmitate, **b**, oleate, and **c**, linoleate, under control and clamp conditions (N=5). **d**, Glycemia during intralipid clamp (N=6). Levels of the three major circulating fatty acids, **e**, palmitate, **f**, oleate, and **g**, linoleate, under intralipid clamp (N=4). **h**, Levels of insulin over a 24-hr period in mice fed with the custom low-fat diet (LFD) or ketogenic diet (KD) (N=6). In all figures, data are shown as mean±SD. Significance is represented as *p < 0.05, **p < 0.01, and ***p < 0.001, ****p < 0.0001, determined by two tailed student’s t-test.

**Figure S4.**
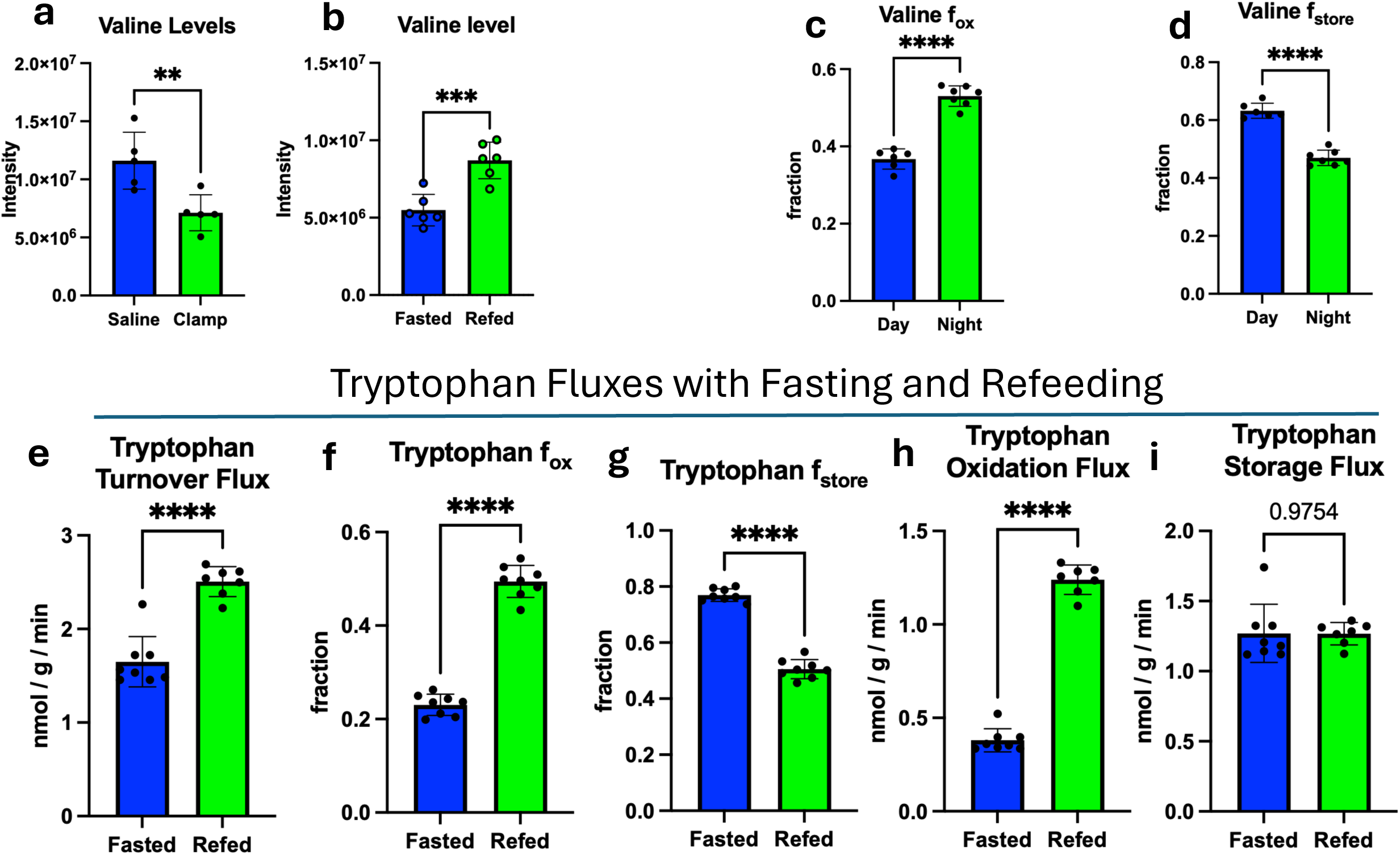
Levels of circulating valine and validation of valine fluxes with tryptophan tracing. **a**, Tryptophan turnover flux under fasted (N=8) and refed conditions (N=7). **b**, Tryptophan f_ox_ and, **c**, f_store_ under fasted (N=8) and refed (N=8) conditions. **d**, Tryptophan storage flux under fasted (N=8) and, **e,** refed conditions (N=7). **f**, Valine levels under control and clamp (N=5). **g**, Valine levels under fasted (N=6) and refed (N=6). **h**, f_ox_ and, **i**, f_store_ of valine between the 12-hour day (N=6) and 12-hr night (N=7) period. In all figures, data are shown as mean±SD. Significance is represented as *p < 0.05, **p < 0.01, and ***p < 0.001, ****p < 0.0001, determined by two tailed student’s t-test.

**Figure S5.**
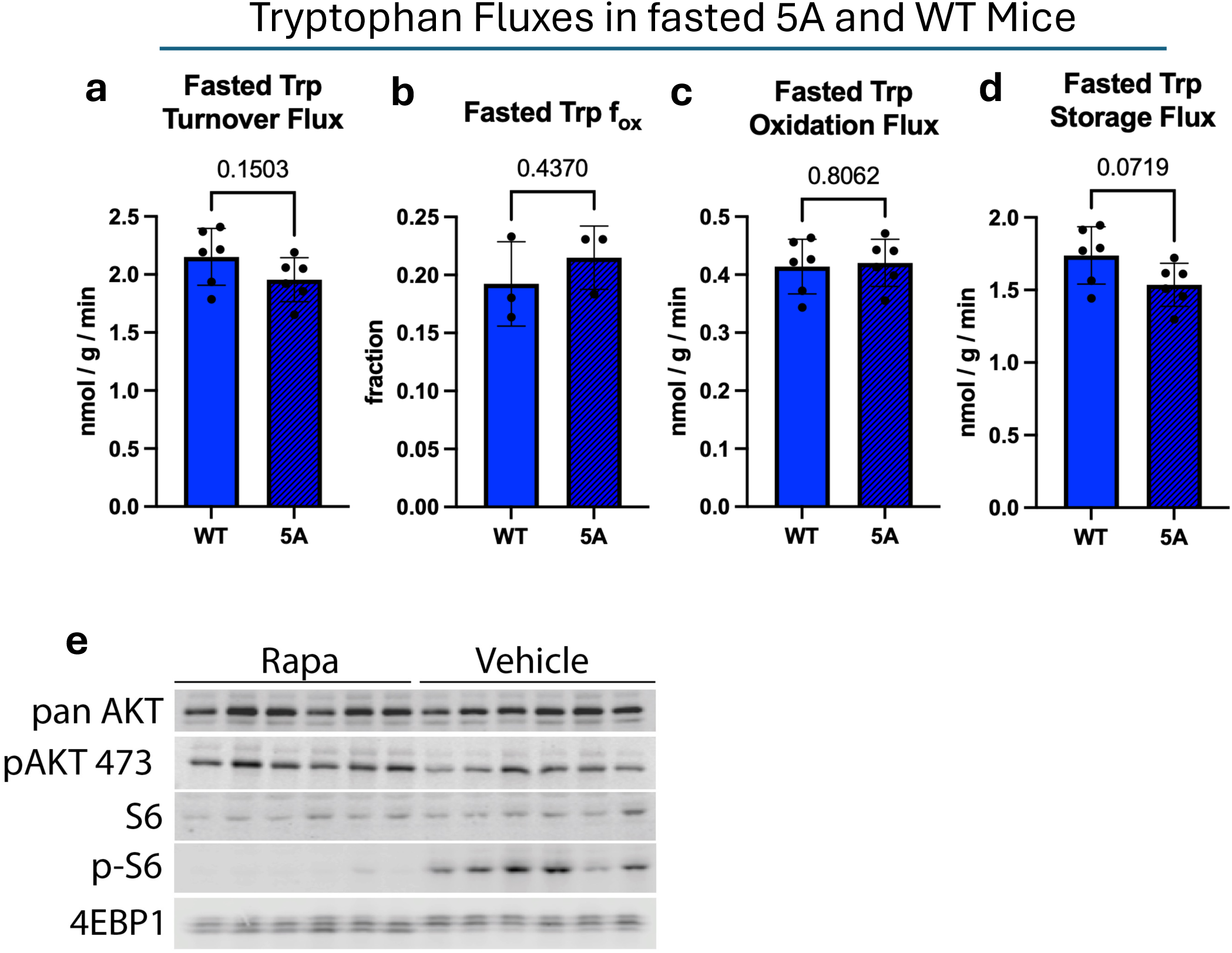
Validation of mTORC1 inhibited models. **a**, Tryptophan turnover flux under fasted condition in WT and 5A (N=6) mice. **b**, Tryptophan f_ox_ under fasted conditions in WT (N=3) and 5A (N=3) mice. **c**, Tryptophan oxidation and, **d**, storage fluxes under fasted conditions in WT (N=6) and 5A (N=6) mice. **e**, Western blot showing lack of mTORC1 activation in Rapamycin treated mice compared to vehicle treated mice (N=6). In all figures, data are shown as mean±SD. Significance is represented as *p < 0.05, **p < 0.01, and ***p < 0.001, ****p < 0.0001, determined by two tailed student’s t-test.

