## Supplemental Table 1 for "Insulin is predominantly anti-catabolic, not anabolic, for circulating nutrient stores"

Table S1: ^13^C nutrient concentrations and infusion rate used for CO_2_ labeling and for serum/tissue labeling

| Tracer | Conc. mM | Conc. mM | Infusion |
| --- | --- | --- | --- |
|  | for ^13^CO^2^ | for serum/tissue labeling | ul/min/g |
| Glucose | 20-60 | 200 | 0.1 |
| Valine | 20 | 20 | 0.1 |
| Tryptophan | 5.8 | 5.8 | 0.1 |
| C16:0 | 2 | 10 | 0.1 |
| C18:1 | 9.81 | 49.09 | 0.1 |
